# Network size regulates the balance between reuse and reconstruction of neural dynamics during reversal learning

**DOI:** 10.64898/2026.11.26.769384

**Authors:** Masahiro Nakamura, Tomoki Kurikawa

## Abstract

Neural-system size is a fundamental quantitative property that may influence cognitive function. While larger neural systems have been associated with enhanced cognitive performance, how system size contributes to cognitive flexibility remains poorly understood. In particular, it is unclear whether size influences not only how efficiently a system learns but also how previously established neural dynamics are reorganized when learned associations must change. We addressed this question using recurrent neural networks trained on a reversal-learning task. Despite reaching the same performance criterion, networks differed strikingly in how their internal dynamics changed across reversal. Some networks largely preserved pre-reversal population trajectories, thereby reusing previously established dynamics, whereas others substantially reorganized them, effectively reconstructing their dynamical structure. This continuum of adaptation strategies was particularly broad in small networks. Importantly, the extent of reorganization was related to network properties established before reversal: networks with larger pre-reversal recurrent weights tended to exhibit stronger reconstruction. We then examined whether the balance between reuse and reconstruction depended systematically on network size. As network size increased, changes in internal dynamics became progressively smaller and less variable, indicating increasing convergence toward the reuse strategy. Larger networks also learned both the initial and reversed mappings more rapidly and consistently. Thus, network size shapes not only learning efficiency but also the strategy by which previously learned population dynamics are modified during flexible adaptation, shifting the balance from diverse reuse–reconstruction strategies in small networks toward consistent reuse in larger networks.

## 1 Introduction

Neural-system size is a key quantitative attribute that may constrain cognitive abilities. Comparative studies have documented associations between brain size and cognitive performance across species (MacLean et al. 2014; Deaner et al. 2007). Although brain size and neuron number do not correspond one-to-one across species (Olkowicz et al. 2016), they are often positively related. For example, brain size scales approximately isometrically with neuron number across primate species (Herculano-Houzel et al. 2007; Azevedo et al. 2009), and selective breeding for larger brain size in guppies was accompanied by increased neuron numbers in the whole brain and telencephalon (Marhounová et al. 2019). Together, these findings suggest that the number of neurons may be an important quantitative factor underlying the computational capacity of a neural system.

This size dependence may be particularly relevant to cognitive flexibility, the ability to adapt behavior when previously learned relationships change. Such flexibility includes adjusting future choices based on recent action outcomes (Handa et al. 2024) and updating learned associations when reward contingencies are reversed (Izquierdo et al. 2017; Kim et al. 2025). Reversal learning provides a standard paradigm for studying the latter form of behavioral adaptation across species (Izquierdo et al. 2017). In a reversal-learning task, large-brained and small-brained guppies learned the initial discrimination at similar rates, whereas large-brained individuals adapted more rapidly after reward reversal, made fewer errors, and reached a higher level of performance (Buechel et al. 2018). These findings suggest that neural-system size may be particularly important when an existing behavioral solution must be updated rather than learned de novo. However, the neural mechanisms underlying the effect of system size on cognitive flexibility remain unclear.

Recurrent neural network (RNN) models have provided a useful framework for relating cognitive computations to neural population dynamics (Sussillo and Barak 2013; Barak 2017; Mante et al. 2013; Yang et al. 2019; Kurikawa et al. 2018). Population-level recordings have shown that flexible rule learning can be accompanied by transitions between distinct prefrontal ensemble states (Durstewitz et al. 2010). More recently, this approach has been applied directly to reversal learning. In a probabilistic reversal-learning task, Kim et al. (2025) analyzed prefrontal population activity in monkeys together with task-trained RNNs and found that reversal-related information was represented by stable population activity at the beginning of each trial, which provided an initial condition for subsequent task-related neural trajectories. These findings demonstrate that flexible adaptation can be characterized in terms of the internal dynamical structure of recurrent networks. However, whether and how such internal representations and their reorganization depend on network size remain unknown.

Here, we used RNNs performing a reversal-learning task to investigate how network size shapes both learning efficiency and the reorganization of neural population dynamics. We refer to the manner in which population dynamics change from before to after reversal as a learning strategy: networks may reuse the dynamical structure established before reversal, preserving pre-reversal population trajectories, or reconstruct their dynamics by substantially reorganizing the underlying state-space structure. We trained networks with different sizes on an initial input–output mapping and then reversed the mapping and continued training. In small networks, the adopted strategies varied widely across realizations, spanning a continuum from reuse to reconstruction despite comparable task performance. As network size increased, however, this variability progressively diminished, and the networks converged toward the reuse strategy, with post-reversal population dynamics remaining increasingly close to those established before reversal. Larger networks also learned the reversed mapping more rapidly. These results reveal a systematic size dependence in how recurrent networks modify previously learned population dynamics during flexible adaptation.

## 2 Materials and Methods

### 2.1 Recurrent neural network model

We used a discrete-time recurrent neural network (RNN) comprising *N* recurrent units, implemented in PyTorch. At each time step *t*, the network received a two-dimensional input vector **x**_*t*_ *∈* ℝ^2^ and generated a two-dimensional output vector **y**_*t*_ *∈* ℝ^2^, which represented the network’s choice (Fig. 1). The hidden state **h**_*t*_ *∈* ℝ^*N*^ was updated according to

**Fig 1.**
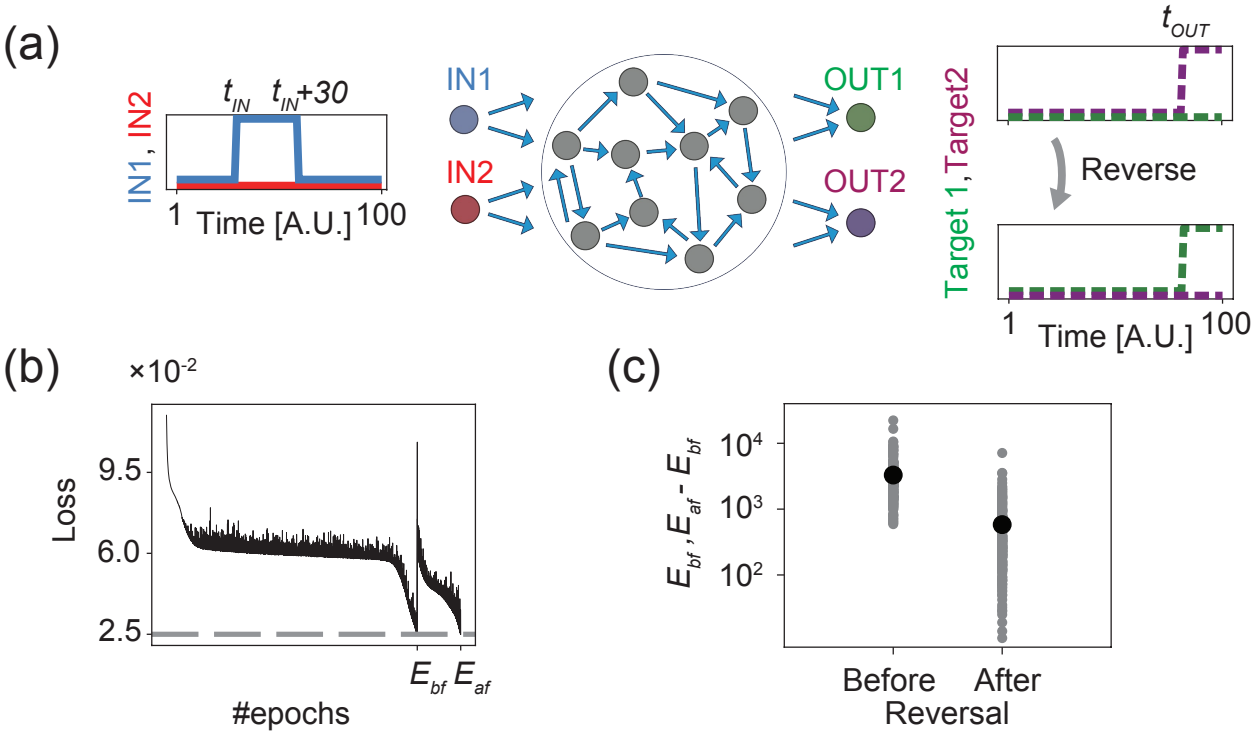
(a) Schematic of the RNN model and time series of input and output units. Under the pre-reversal mapping, when input unit 1 (In 1) is activated (input pattern 1) under the In 1 condition, the RNN is trained to activate target output unit 2 (Out 2) after a delay period. Under the reversed mapping, the correspondence between input and target output patterns is switched. (b) Representative time course of the evaluation loss for a network across training epochs. When the evaluation loss reached the threshold value of 0.025, the input–output mapping was reversed. In this example, (*E*_bf_ = 8628) and (*E*_af_ = 10122). (c) Scatter plot of *E*_bf_ and *E*_af_ *− E*_bf_ across networks for *N* = 32. Each point represents one network, and the large black point indicates the mean.

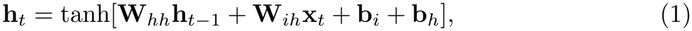

where **W**_*ih*_ *∈* ℝ^*N×*2^ is the input-to-hidden weight matrix, **W**_*hh*_ *∈* ℝ^*N×N*^ is the recurrent weight matrix, **b**_*i*_ *∈* ℝ^*N*^ is the input-bias vector, and **b**_*h*_ *∈* ℝ^*N*^ is the hidden-unit bias vector. The hyperbolic tangent was applied elementwise. The network output was obtained through a linear readout,

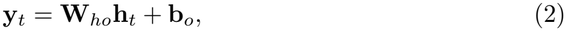

where **W**_*ho*_ *∈* ℝ^2*×N*^ is the hidden-to-output weight matrix and **b**_*o*_ *∈* ℝ^2^ is the output-bias vector.

### 2.2 Parameter initialization and training procedure

The input-to-hidden weight matrix **W**_*ih*_ was initialized using Xavier normal initialization (Glorot and Bengio 2010). Specifically, its elements were sampled from a zero-mean normal distribution with variance

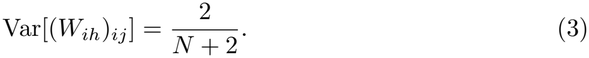

Here, the fan-in and fan-out were 2 and *N*, respectively. The recurrent weight matrix **W**_*hh*_ was initialized as an orthogonal matrix satisfying 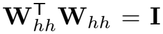. The hidden-to-output weight matrix **W**_*ho*_ and output bias **b**_*o*_ were initialized elementwise from the uniform distribution *U* (*−N* ^*−*1*/*2^, *N* ^*−*1*/*2^). The hidden-unit bias **b**_*h*_ and input bias **b**_*i*_ were initialized independently from the same distribution.

The initial hidden state was not a trainable parameter. At the beginning of each trial, each component of **h**_0_ was sampled independently from *N* (0, 0.05^2^). The three weight matrices and all bias vectors were treated as trainable parameters and optimized by backpropagation through time.

The training objective was the mean squared error between the network output and the target signal, averaged over trials, time points, and output dimensions:

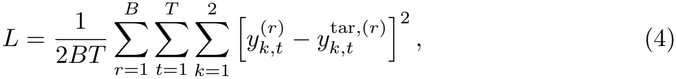

where *B* is the mini-batch size and *T* is the trial duration. Training used a mini-batch size of *B* = 40, and the parameters were updated after each mini-batch. Each epoch comprised one complete pass through the 320 training trials, corresponding to eight parameter updates. Stochastic gradient descent was used with a learning rate of 1 *×*10^*−*3^.

After each epoch, the evaluation loss was calculated using 80 evaluation trials. Training of the pre-reversal mapping continued until the evaluation loss first became less than the criterion *θ* = 0.025; the corresponding epoch was denoted by *E*_bf_. The input–output mapping was then reversed, and training continued from the parameter values obtained at *E*_bf_ until the evaluation loss again became less than *θ*. The corresponding epoch was denoted by *E*_af_, such that *E*_af_ *− E*_bf_ represents the number of epochs additionally required to learn the reversed mapping. We analyzed networks with *N* = 32, 48, 64, 96, 128, 192 and 256. For each network size, 200 networks were trained from independent parameter initializations and subsequently analyzed.

### 2.3 Reversal-learning task

The task comprised two input–output associations. The two input patterns were **I**_1_ = (1, 0)^T^ and **I**_2_ = (0, 1)^T^, and the two target-output patterns were **O**_1_ = (1, 0)^T^ and **O**_2_ = (0, 1)^T^. During the pre-reversal stage, the network was trained on the mappings **I**_1_ *→* **O**_2_ and **I**_2_ *→* **O**_1_. Once the learning criterion was met, the input–output associations were reversed, and the network was retrained on **I**_1_ *→***O**_1_ and **I**_2_ *→***O**_2_.

Each trial consisted of *T* = 100 discrete time steps, indexed from *t* = 1 to *t* = 100. In each trial, either **I**_1_ or **I**_2_ was presented for 30 consecutive time steps during *t*_in_*≤ t < t*_in_ + 30; the input was (0, 0)^T^ at all other time points. For each trial, the input onset time *t*_in_ was independently sampled from a discrete uniform distribution over 16–36.

The target output was defined as a delayed step signal. It remained at (0, 0)^*⊤*^ until the target-output onset (*t*_out_), when it switched to either **O**_1_ or **O**_2_, as specified by the current input–output mapping, and remained at that value until the end of the trial (*t* = 100). For each trial, *t*_out_ was independently sampled from a discrete uniform distribution over 76–85. Each learning stage used 320 training trials and 80 evaluation trials.

### 2.4 Neuronal selectivity analysis

To characterize changes in single-neuron activity following reversal learning, neurons were classified based on their responses during the input and output periods. For each neuron, learning epoch, and input condition, hidden-state activity was averaged across ten trials with different initial states and input-onset times. The output analysis window began at *t* = 76, the earliest possible target-output onset during training. For input selectivity, trials were aligned to input onset before averaging, whereas for output selectivity, activity was averaged without this alignment. For input-period analysis, time was expressed relative to input onset, with *t* = 0 denoting input onset. For output-period analysis, time was expressed using the trial time index (*t* = 1–100). The trial-averaged activity was z-scored using its temporal mean and standard deviation over the full trial. Input- and output-selectivities were then defined relative to their respective pre-onset baselines:

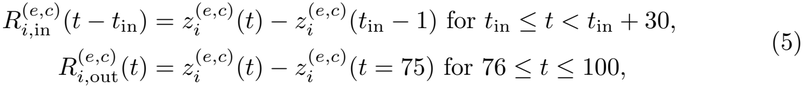

where 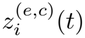 is the z-scored activity of neuron *i* at epoch *e* under condition *c*.

A neuron was considered responsive to a condition if 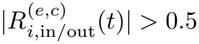 for at least five consecutive time steps within the input period (*t* = 0–29, relative to input onset) or output analysis window (*t* = 76–100, in trial time). This criterion was evaluated separately for the two input and two target-output patterns. Neurons selective only during the input period were classified as input-selective, those selective only during the output period as output-selective, and those selective during both periods as mixed-selective. All others were classified as non-selective. Here, selectivity refers to task-period responsiveness rather than discrimination between patterns.

For population analysis, the five neurons with the lowest average temporal variance across the four condition-by-epoch trajectories were excluded from each network. Category proportions were calculated by pooling the remaining 5,400 neurons across 200 networks with *N* = 32.

### 2.5 Three-dimensional visualization of hidden-state trajectories

For each network, three projection axes were constructed using 40 trajectories (10 trials per input condition at each of the pre- and post-reversal epochs) to visualize the population dynamics. The input and output axes were determined by linear discriminant analysis (LDA) of 40 hidden-state vectors from individual trials at the final time step of input presentation and at *t* = 100, classified by input identity and target output, respectively. Neuronal activity was standardized separately for each LDA, and the resulting coefficient vectors were transformed back to the original hidden-state coordinates by dividing by the corresponding neuron-wise standard deviations.

The third axis was defined as the first principal component of pre-input activity (*t* = 0–15) from In 1 condition at both epochs. The three directions were orthonormalized using Gram–Schmidt in the order input, output, and pre-input activity, yielding **u**_*I*_, **u**_*O*_, and **u**_*S*_. Hidden states were then projected as

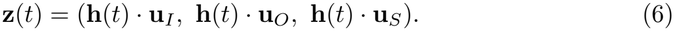

The same axes were used for pre- and post-reversal trajectories within each network. Trajectory distances were calculated in the original *N*-dimensional space rather than the projected space.

### 2.6 Distance between pre- and post-reversal trajectories

To quantify reversal-induced changes in pre-input neural dynamics, we compared hidden-state trajectories at epochs *E*_bf_ and *E*_af_ using 20 trials per epoch (ten per input condition), with initial hidden states and input-onset times matched between epochs for each trial. Hidden states were averaged across trials at each epoch, and the normalized trajectory distance was defined as

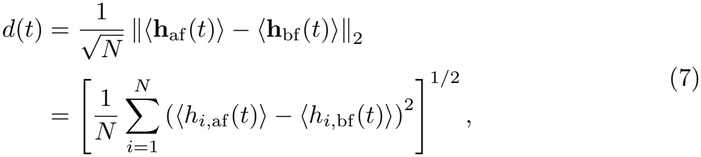

where angle brackets denote trial averaging. Normalization by 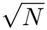 gives the root-mean-square difference per neuron. We defined the pre-input displacement as *D* = *d*(*t*_pre_), with *t*_pre_ = 15, the last time step before the earliest possible input onset (*t* = 16). For Fig. 3b, *d*(*t*) was calculated for a single matched pair of trajectories, without trial averaging.

**Fig 2.**
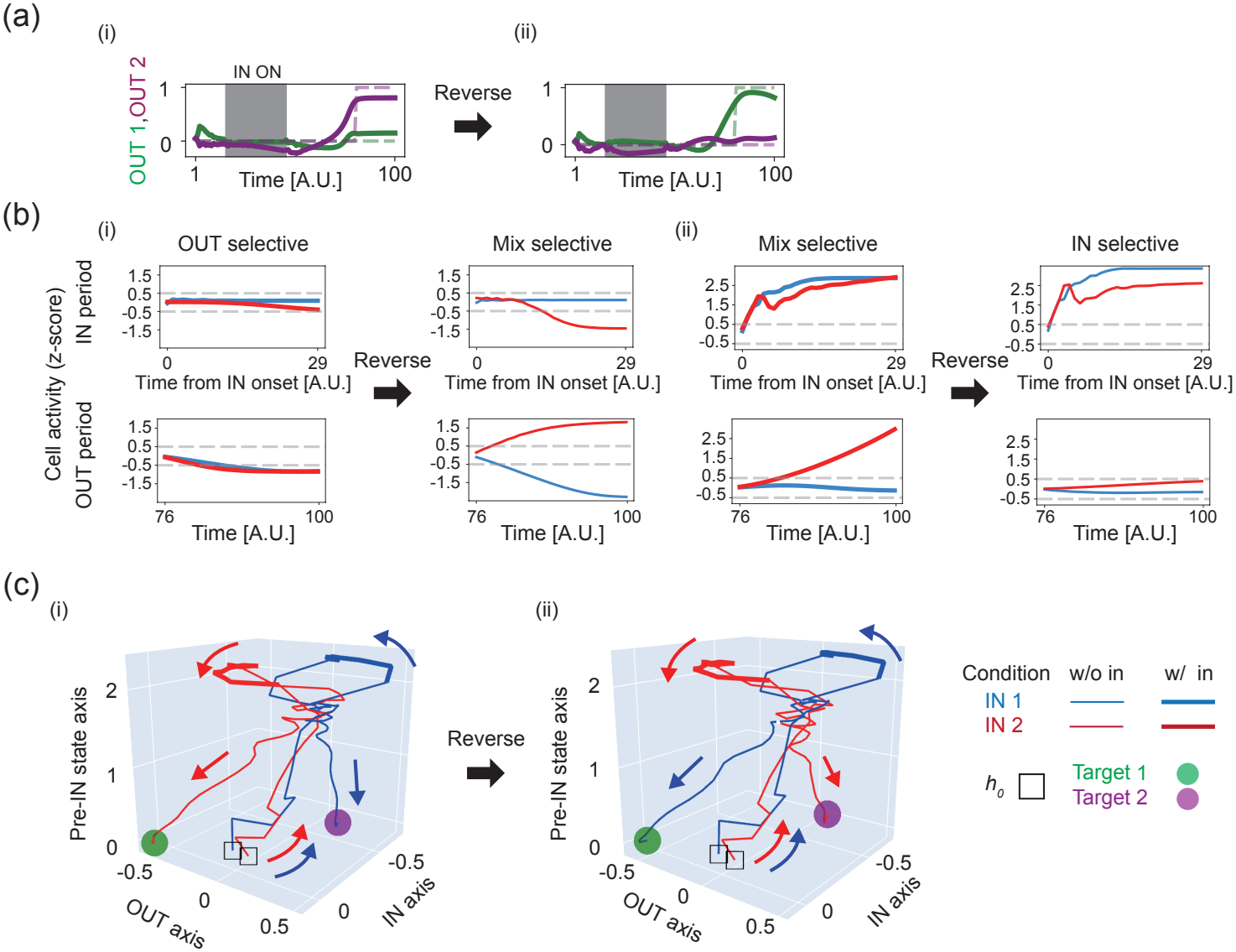
(a) Example dynamics of output units 1 and 2 at epoch *E*_bf_ (i) and epoch *E*_af_ (ii), shown in green and purple, respectively. Both panels show output dynamics for In 1 condition. The gray shaded region indicates the input-presentation period and the dashed lines indicate the target signals. (b) Representative examples of changes in hidden-neuron selectivity across reversal learning. (i) A neuron that changed from output-selective to mixed-selective. (ii) A neuron that changed from mixed-selective to input-selective. Each example contains four panels: the upper and lower rows show input-period and output-period responses, respectively, and the left and right columns show activity at *E*_bf_ and *E*_af_, respectively. Traces show baseline-subtracted z-scored activity (see Methods). Gray dashed lines indicate the response thresholds (*±* 0.5). Trace colors indicate the input conditions; the legend shared with panel (c) is shown at the lower right of the figure. (c) Representative single-trial neural trajectories for In 1 and In 2 conditions at *E*_bf_ (i) and *E*_af_ (ii). The trajectories before and after reversal are projected onto the same three-dimensional axes (see Methods). Thick segments indicate the input-presentation period.

**Fig 3.**
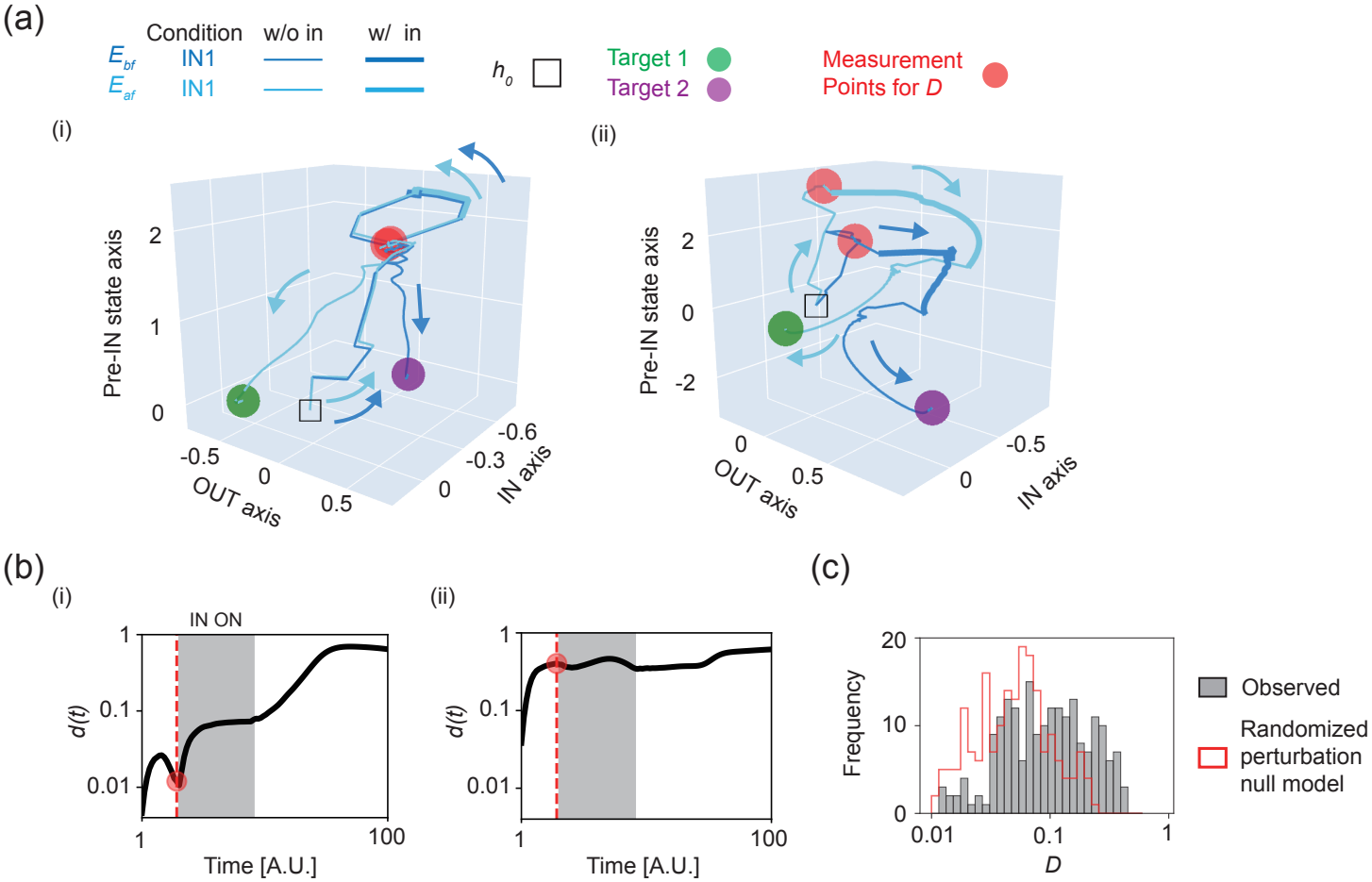
(a) Representative neural trajectories in two networks with *N* = 32: (i) a trajectory-preserving network and (ii) a trajectory-reorganizing network. In each network, the single-trial trajectories for In 1 condition at *E*_bf_ and *E*_af_ are projected onto the identical three-dimensional axes (see Methods). Thick segments indicate the input-presentation period. Red points indicate the time point, *t*_pre_, used to calculate the single-trial distance shown in panel (b). (b) The trajectory distances *d*(*t*) for the networks shown in (a)(i) and (a)(ii) are plotted in (i) and (ii), respectively. The red point indicates *t*_pre_. The y-axis is shown on a logarithmic (base-10) scale. (c) Distribution of *D* for observed networks (gray) and the randomized null model (red outline), with *N* = 32 and 200 networks. The x-axis is shown on a logarithmic (base-10) scale.

### 2.7 Randomized perturbation null model

We constructed a randomized perturbation null model using the 200 networks with *N* = 32. Reversal-related parameter changes were defined as the differences between epochs *E*_af_ and *E*_bf_. For each network *r*, the mean *µ*_*W,r*_ and variance 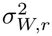 were calculated across all *N × N* recurrent-weight changes, including diagonal elements. Similarly, the mean *µ*_*b,r*_ and variance 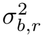 were calculated across the *N* changes in the effective hidden bias, **b**_*i*_ + **b**_*h*_.

For each network, perturbations were sampled independently across elements using parameters estimated specifically for that network.

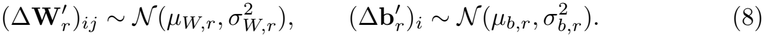

The perturbations were added to the corresponding pre-reversal parameters, with the effective bias perturbation divided equally between **b**_*i*_ and **b**_*h*_. Other parameters remained unchanged, and no further training was performed. One null network was generated per original network. Its distance *D*^*′*^ from the corresponding pre-reversal network was calculated using the same 20 trials and initial hidden states as in Section 2.6.

The across-network variances of untransformed *D* and *D*^*′*^ were compared using a one-sided paired Grambsch test (Grambsch 1994). The alternative hypothesis was that the observed variance exceeded the null variance. Approximate *p*-values were obtained using the standard normal distribution, with a significance level of 0.05.

## 3 Results

### 3.1 Reversal learning reorganizes neural dynamics

We first examined how learning shaped the neural dynamics in the recurrent network and the resulting output behavior. Figure 1b shows a representative learning curve. After training began, the evaluation loss gradually decreased, transiently plateauing at approximately 0.06, and eventually fell below the learning criterion *θ* (*θ* = 0.025 in this study), indicating successful acquisition of the pre-reversal input–output mapping. We denote by *E*_bf_ the epoch at which the evaluation loss first reached this criterion. Immediately after *E*_bf_, the required input–output mapping was reversed, such that the target outputs associated with the two inputs were exchanged. This reversal caused a transient increase in the evaluation loss. With further training, however, the network rapidly adapted to the reversed mapping and the loss again fell below the criterion. We denote by *E*_af_ the epoch at which the loss first reached the criterion after reversal. Thus, *E*_af_ *− E*_bf_ represents the number of training epochs required to acquire the reversed mapping. The values of *E*_bf_ and *E*_af_ varied across network realizations. To quantify this variability, we trained 200 independently initialized networks and measured both quantities (Fig. 1c). The number of epochs required for reversal learning, *E*_af_ *− E*_bf_, tended to be smaller than the number required for initial learning, *E*_bf_. This result suggests that the networks did not learn the reversed mapping entirely from scratch, but instead reused some of the structure acquired during pre-reversal learning.

We next examined the network outputs before and after reversal learning. At *E*_bf_, the output activity closely matched the target output specified by the pre-reversal mapping (Fig. 2a(i)). At epoch *E*_af_, similarly, the network correctly generated the target output specified by the reversed mapping (Fig. 2a(ii)). Thus, the network successfully performed both the original and reversed tasks at the corresponding stages of learning.

To determine how neural representations were modified by reversal learning at the single-neuron level, we analyzed changes in neuronal selectivity between epochs *E*_bf_ and *E*_af_. For each neuron, responsiveness to inputs and outputs was assessed during the input and output periods using baseline-subtracted, z-scored trial-averaged activity (10 trials per input condition) and a predefined response threshold (see Methods). Based on these response profiles, neurons were classified as input-selective, output-selective, or mixed-selective.

Figure 2b shows representative neurons whose selectivity changed during reversal learning. The neuron in Fig. 2b(i) changed from output-selective to mixed-selective. Before reversal, its activity remained near baseline during the input period for both input conditions but showed strong deviations during the output period. After reversal, its activity met the response criterion during both periods, indicating mixed selectivity. In contrast, the neuron in Fig. 2b(ii) changed from mixed-selective to input-selective. These examples illustrate how reversal learning can reorganize the task-related selectivity of individual neurons. Despite these changes at the single neuron level, the overall proportions of the three selectivity classes remained broadly similar before and after reversal. Specifically, the fraction of input-selective neurons changed from 3.07% to 3.72%, the fraction of output-selective neurons changed from 3.61% to 3.24%, and the fraction of mixed-selective neurons changed from 93.31% to 93.04%. Thus, reversal learning reorganized which individual neurons expressed particular forms of selectivity without substantially changing the population-wide distribution of selectivity classes. We next examined the population-level neural dynamics by visualizing the neural trajectories in three dimensions. Figure 2c shows neural activities at epochs *E*_bf_ and *E*_af_ projected onto the input, output, and residual state axes (see Methods).

The same three axes were used for the pre- and post-reversal trajectories; therefore, the trajectories in Fig. 2c(i) and Fig. 2c(ii) are represented in the same coordinate system. At epoch *E*_bf_, the population trajectories corresponding to the two input conditions diverged following input onset (Fig. 2c(i)). During input presentation, the neural state approached an input-specific region. After input offset, it moved away from this region and subsequently approached a choice-specific activity pattern. A similar input-dependent divergence was observed at epoch *E*_af_ (Fig. 2c(ii)). Thus, both before and after reversal learning, the network distinguished the two inputs by generating condition-specific neural trajectories.

### 3.2 Reversal learning induces heterogeneous reorganization of neural trajectories in small networks

We next asked how the neural dynamics established during pre-reversal learning were reorganized to implement the reversed input-output mapping. We first focused on small-size networks (here, *N* = 32). Although all networks successfully learned the same task and reached the same post-reversal performance criterion, the extent to which their neural trajectories changed across reversal varied substantially. In some networks, the post-reversal trajectories remained close to the pre-reversal trajectories during the period preceding input onset. In others, the trajectories were markedly displaced even before the input was presented. Thus, networks with comparable behavioral performance could differ substantially in their internal dynamical implementation of the reversed mapping.

We first illustrate two representative examples. Figure 3a(i) shows a network in which the neural trajectories at epochs *E*_bf_ and *E*_af_ were projected into the same three-dimensional coordinate system. These trajectories are obtained from the conditions of the same inputs (and consequently, the opposite targets). During the pre-input period, the trajectories before and after reversal nearly overlapped, indicating that the autonomous dynamics established during pre-reversal learning were largely preserved. After input onset, the trajectories evolved toward the choice-specific regions appropriate for the respective input-output mappings. Thus, this network implemented the reversed mapping while retaining much of its pre-input dynamical scaffold.

In contrast, the network shown in Fig. 3a(ii) exhibited a pronounced displacement of the neural trajectory across reversal. The trajectory at epoch *E*_af_ differed from that at epoch *E*_bf_ well before input onset. Nevertheless, this network achieved the same post-reversal performance as the trajectory-preserving network. These examples therefore illustrate that reversal learning can be accompanied by widely varying degrees of reorganization of the pre-input neural dynamics.

To quantify the temporal development of this reorganization, we calculated the normalized Euclidean distance between the pre- and post-reversal neural states, *d*(*t*) (see Methods). In the trajectory-preserving example, *d*(*t*) remained small throughout the pre-input period and increased primarily after input onset (Fig. 3b(i)). In the trajectory-reorganizing example, by contrast, *d*(*t*) surged shortly after trial onset and was sufficiently large before input onset (Fig. 3b(ii)), demonstrating that the neural dynamics had been reorganized even before the task-related input was presented.

We next quantified this network-to-network variability using the distance immediately before input onset,

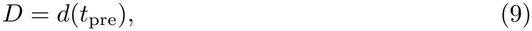

where *t*_pre_ is defined as *t*_pre_ = min_all trials_ *t*_in_ *−* 1, corresponding to the time point immediately before the earliest possible input onset, *t*_pre_ = 15, in this study (see Methods). Because *D* was measured before input presentation, it quantifies the extent to which reversal learning altered the pre-input neural state. For *N* = 32, the distribution of *D* peaked at approximately 0.1 but was broad (Fig. 3c, gray bars), indicating a continuum from near-complete preservation of the pre-reversal state to substantial reorganization. To assess whether this variability exceeded that expected from unstructured parameter changes at the same network size, we compared the observed distribution of *D* with a randomized perturbation null model that preserved, for each network, the means and variances of the observed recurrent-weight and bias changes while removing their elementwise structure (see Methods; Fig. 3c, red outline). The across-network variance of *D* was 4.38 times greater in the observed networks than in the null model (one-sided paired Grambsch test, *p <* 10^*−*13^). Thus, even among networks with the same architecture, task, and performance criterion, reversal learning produced substantially greater diversity in the reorganization of internal neural dynamics than expected from unstructured parameter changes alone.

### 3.3 Strategy is determined before reversal

We next explored what determined the strategy. To this end, we first examined whether *D* was related to the efficiency of reversal learning and found that *D* was strongly positively correlated with the number of training epochs required to acquire the reversed mapping, *E*_af_ *− E*_bf_ (*R* = 0.79, *p <* 10^*−*43^, both variables log10-transformed; Fig. 4a(i)). Networks with smaller *D*, and therefore greater preservation of their pre-reversal trajectories, acquired the reversed mapping more rapidly. In contrast, networks that underwent greater pre-input trajectory displacement required more training epochs to reach the post-reversal criterion. Further, we examined the relation between *D* and the magnitude of recurrent-weight changes during reversal learning,

**Fig 4.**
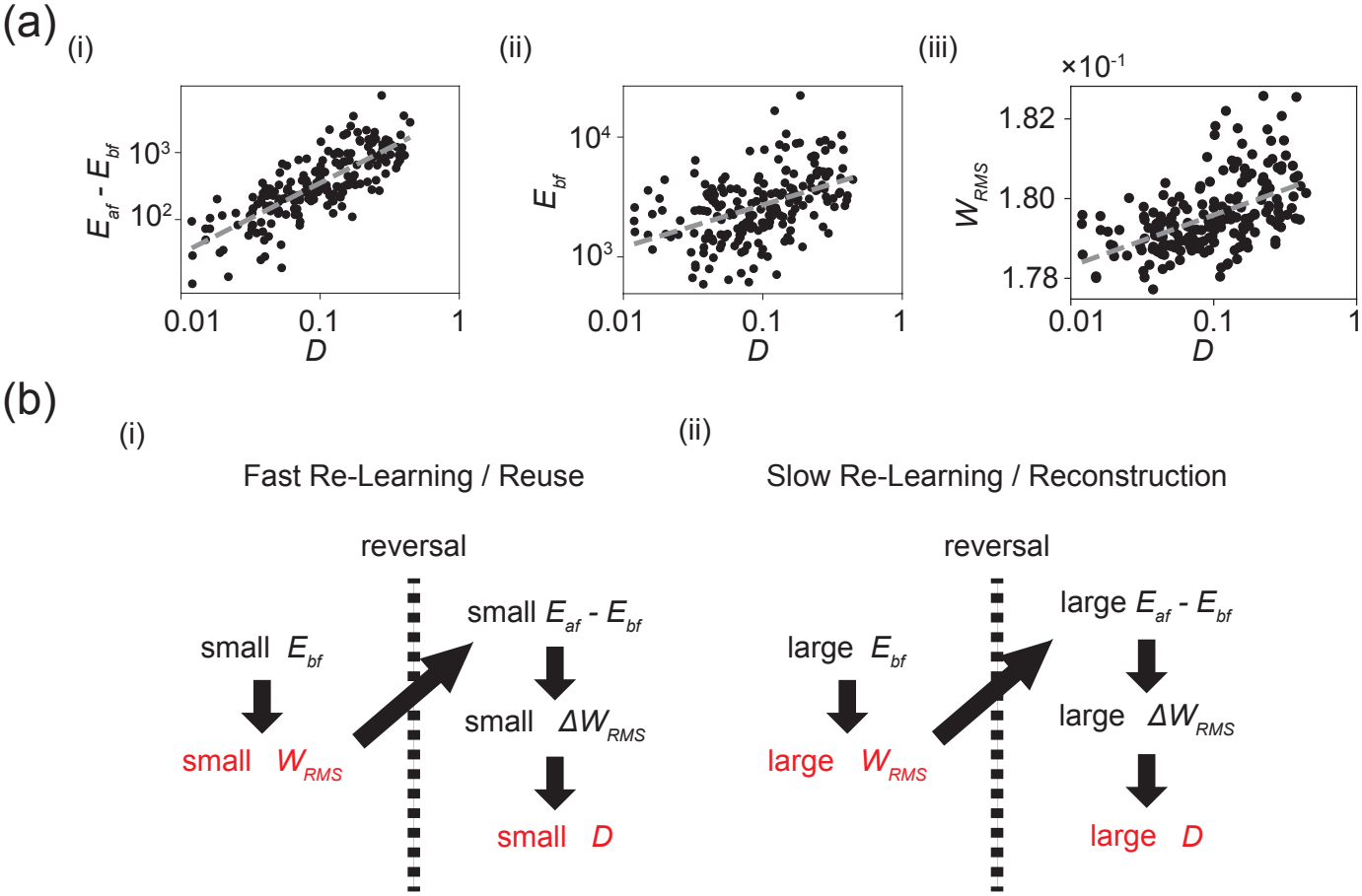
(a) Relationships between *D*, learning time, and recurrent weight magnitude for *N* = 32. (i) Scatter plot of *E*_af_ *− E*_bf_ against *D*. The x- and y-axes are shown on logarithmic (base-10) scales. (ii) Scatter plot of *E*_bf_ against *D*. The x- and y-axes are shown on logarithmic (base-10) scales. (iii) Scatter plot of the pre-reversal RMS recurrent synaptic weight (*W*_RMS_) against *D*. The x-axis is shown on a logarithmic (base-10) scale. (b) Schematic illustration of a possible mechanism underlying the formation of reversal-learning strategies: (i) fast re-learning with reuse and (ii) slow re-learning with reconstruction of pre-reversal dynamics.

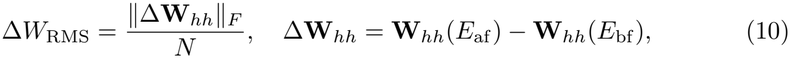

where *∥*Δ**W**_*hh*_ *∥*_*F*_ indicates the Frobenius norm of Δ**W**_*hh*_. Δ*W*_RMS_ was positively correlated with *D* (*R* = 0.78, *p <* 10^*−*40^, *D* log10-transformed; Supplementary Fig. 1a, Online Resource 1). Therefore, these results imply that shorter learning for the reversal induced the smaller modification of the recurrent connectivity, then resulting in the smaller change in the trajectories before the input onset.

Thus far, we have analyzed the *D*-related change after the target mapping is reversed. Next, we asked if any property before the reversal was related to *D*. Notably, we found that *D* was positively correlated with the number of epochs required to learn the initial mapping, *E*_bf_ (*R* = 0.46, *p <* 10^*−*11^, both variables log10-transformed; Fig. 4a(ii)). We then quantified the magnitude of recurrent synaptic weights at epoch *E*_bf_ using the RMS weight per connection, defined as

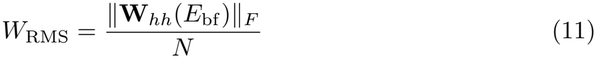

*W*_RMS_ was positively correlated with *D* (*R* = 0.52, *p <* 10^*−*14^, *D* log10-transformed; Fig. 4a(iii)). Moreover, *E*_bf_ was itself positively correlated with *W*_RMS_ (*R* = 0.58, *p <* 10^*−*19^, *E*_bf_ log10-transformed; Supplementary Fig. 1b, Online Resource 1), indicating that networks requiring longer initial training tended to develop larger recurrent weights. Together, these relationships suggest that the extent of reorganization during reversal learning is not determined entirely de novo but is partly constrained by network properties acquired during initial learning. One possible interpretation is that networks with larger recurrent weights develop more strongly specialized pre-reversal dynamics, making it more difficult to preserve the original dynamical scaffold when the input-output mapping is reversed (Fig. 4b).

### 3.4 Increasing network size reduces reversal-induced reorganization

Thus far, our analyses of networks with *N* = 32 revealed substantial across-network variability in the reorganization induced by reversal learning. We next asked whether this broad variability is a characteristic of small networks or whether the extent of reversal-induced trajectory divergence changes systematically with network size. We therefore varied *N* and quantified both learning speed and the displacement of the neural state immediately before input onset.

For each network size, we trained and analyzed 200 independently initialized networks. During learning of the pre-reversal mapping, *E*_bf_ decreased as *N* increased, and its across-network variability was also reduced (Fig. 5a(i)). The same trend was observed during learning after reversal: *E*_af_ *− E*_bf_ also decreased with *N*, and the distribution became progressively narrower (Fig. 5a(ii)). Thus, larger networks learned both the original and reversed mappings more rapidly and more consistently. Across the tested network sizes, reversal learning generally required fewer epochs than initial learning, consistent with the idea that the reversed mapping was acquired by modifying and reusing structure established during pre-reversal learning rather than by learning entirely from scratch.

**Fig 5.**
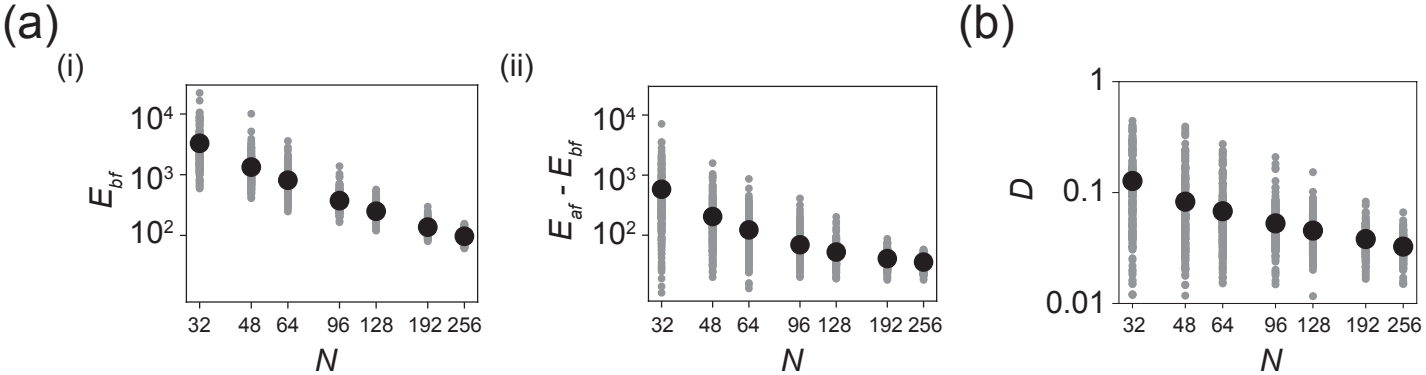
Network-size dependence of learning and state-selective reorganization across reversal. (a) The number of training epochs required for learning before reversal, *E*_bf_, and after reversal, *E*_af_ *− E*_bf_, for different network sizes *N* are plotted in (i) and (ii), respectively. The x- and y-axes are shown on logarithmic (base-10) scales. (b) *D* is plotted for different network sizes *N*. The x- and y-axes are shown on logarithmic (base-10) scales. In all panels, each point represents one independently initialized network (200 for each network size), and the large black point indicates the mean.

We next asked whether network size also affected the extent of reversal-induced reorganization of pre-input neural dynamics, quantified by *D*. As *N* increased, the distribution of *D* shifted toward zero and became markedly narrower (Fig. 5b). The mean value of *D* was greater than 0.1 for *N* = 32 but fell below 0.1 for *N* = 256. Thus, the reversal-induced change of the pre-input neural state was progressively reduced as network size increased. Because smaller *D* indicates stronger preservation of the pre-reversal trajectory, larger networks implemented the reversed mapping with progressively smaller changes to the pre-input dynamical scaffold. Small networks, by contrast, exhibited a broad range of internal reorganizations despite reaching the same behavioral solution. Network size therefore regulated both learning efficiency and the extent to which reversal learning perturbed the intrinsic recurrent dynamics; the associated pre-input state displacement decreased systematically with increasing network size.

## 4 Discussion

In this study, we investigated how network size affects the reorganization of population dynamics during reversal learning. Although all networks achieved comparable task performance, the extent of this reorganization varied substantially across networks. In small networks, the degree of reorganization varied widely, ranging from strong reuse of pre-reversal population dynamics to substantial reconstruction, and this variability was significantly greater than that expected from the randomized perturbation null model. As network size increased, this diversity progressively diminished, and the adopted strategies became increasingly concentrated toward reuse. Larger networks also learned both the initial and reversed mappings more rapidly. Thus, network size influenced not only learning efficiency, but also the strategy by which previously established population dynamics were modified during subsequent adaptation.

This finding is consistent with an emerging view that flexible learning does not necessarily require neural representations to be constructed de novo for each new problem. Studies using RNNs have shown that representations and dynamical structures can be shared across related tasks and reused during sequential learning (Yang et al. 2019; Duncker et al. 2020). Consistent with this broader dynamical system view, physiological studies have shown that flexible behavior can be implemented through rapid reconfiguration of frontal cortical dynamics (Remington et al. 2018). Goudar et al. (2023) showed that sequentially trained networks developed low-dimensional schemas representing task variables shared across problems, and that reuse of these schemas facilitated subsequent learning by reducing the required changes in connectivity. Similarly, Driscoll et al. (2024) demonstrated that dynamical motifs, including attractors, decision boundaries, and rotational dynamics, can be reused and repurposed across related computations. Our results extend this view by showing that the balance between reuse and reconstruction of existing population dynamics depends systematically on network size. The diversity observed in small networks also emphasizes that equivalent behavioral performance does not imply a unique internal neural solution.

Independently trained RNNs can solve the same task while developing substantially different representations, connectivity patterns, and neural dynamics. Huang et al. (2025), for example, reported that such solution degeneracy across independently initialized networks decreases with increasing network size, leading to more consistent internal solutions. Related diversity in neural computations across individuals has also been observed in biological systems (Kurikawa et al. 2018; Pagan et al. 2025). The variability examined here is related but conceptually distinct. Rather than comparing different networks after independently learning the same task, we examined how an already trained network modifies its established dynamics when the task mapping is reversed. The continuum from reuse to reconstruction therefore reflects variability in the strategy of adaptation. The shift toward reuse in larger networks suggests that network size influences not only which internal solution is learned, but also how that solution is modified when task demands change.

At first glance, increasing network size might be expected to slow learning because the number of trainable parameters grows rapidly with *N*. Contrary to this intuition, larger networks learned both the initial and reversed mappings more rapidly. One possible explanation is over-parameterization: increasing network size can increase the dimensionality of parameter sets that achieve low training error and improve the convergence properties of gradient-based optimization (Du et al. 2019; Allen-Zhu et al. 2019; Cooper 2021). Thus, although larger networks contain more parameters, they may also provide more accessible routes to a solution that performs the task. The theoretical mechanism underlying this size dependence in recurrent networks, however, remains to be clarified.

These results provide a possible computational perspective on the relationship between neural-system size and cognitive flexibility. Brain size and neuron number are not equivalent measures across taxa (Olkowicz et al. 2016), although brain size scales approximately with neuron number within primates (Herculano-Houzel et al. 2007). Moreover, experimental selection for increased brain size in guppies was accompanied by increased neuron numbers (Marhounová et al. 2019), and large-brained guppies showed improved performance when previously learned reward associations were reversed (Buechel et al. 2018). Although our model does not establish a direct correspondence between the number of units in an RNN and the number of neurons in a biological brain, the present results suggest a possible functional consequence of increasing the number of available neural units: a larger neural system may accommodate a new mapping while preserving more of the population dynamics established through previous learning. From this perspective, an advantage of neural-system size may lie not simply in increased representational capacity, but in the ability to incorporate new task requirements while retaining useful pre-existing dynamical structure.

The prefrontal cortex (PFC) is particularly relevant in this context because it plays a central role in cognitive control and in flexibly configuring neural activity according to current goals and task context (Miller and Cohen 2001; Stokes et al. 2013; Mante et al. 2013; Miller and Constantinidis 2024), while its absolute size and number of neurons vary substantially across primate species (Gabi et al. 2016). Our results therefore raise a testable hypothesis: the number of neural elements available within PFC circuits may influence the extent to which previously established population dynamics are retained and reused when new task demands are introduced. This hypothesis could be tested by comparing learning-related population dynamics during analogous tasks across species with different PFC sizes or neuron numbers.

Several limitations should be considered. We studied relatively small RNNs (*N* = 32–256) performing a deliberately simple reversal-learning task, whereas biological neural systems contain far more neurons and adapt to substantially richer task structures. Moreover, our networks were trained using standard supervised learning and do not incorporate many biological constraints on connectivity, plasticity, and neural dynamics. The present results should therefore be interpreted as identifying a computational relationship between system size and adaptation strategy rather than as a direct model of a particular biological circuit. An important next step will be to test whether the size-dependent convergence toward reuse persists in larger networks, more complex rule-switching and continual-learning tasks, and networks with biologically motivated architectures and learning rules. Ultimately, comparisons with population-level neural recordings during learning could determine whether neural systems of different sizes similarly differ in the degree to which previously established dynamics are preserved or reconstructed during flexible adaptation.

## Acknowledgments

This work is supported by Japan Society for the Promotion of Science (JSPS) KAKENHI (Nos 26K14982, 25H02622 and 25K02550 for T.K.) and Special Research Expenses in Future University Hakodate (T.K.).

## Statements and Declarations

### Data availability

The datasets generated and analyzed during the current study will be made publicly available upon acceptance of the manuscript. Until then, the datasets are available from the corresponding author upon reasonable request.

## References

Allen-Zhu Z, Li Y, Song Z (2019) A Convergence Theory for Deep Learning via Over-Parameterization. In: Proceedings of the 36th International Conference on Machine Learning, Proceedings of Machine Learning Research, vol 97. PMLR, pp 242–252, URL https://proceedings.mlr.press/v97/allen-zhu19a.html

Azevedo FAC, Carvalho LRB, Grinberg LT, et al (2009) Equal numbers of neuronal and nonneuronal cells make the human brain an isometrically scaled-up primate brain. Journal of Comparative Neurology 513(5):532–541. 10.1002/cne.21974

Barak O (2017) Recurrent neural networks as versatile tools of neuroscience research. Current Opinion in Neurobiology 46:1–6. 10.1016/j.conb.2017.06.003

Buechel SD, Boussard A, Kotrschal A, et al (2018) Brain size affects performance in a reversal-learning test. Proceedings of the Royal Society B: Biological Sciences 285(1871):20172031. 10.1098/rspb.2017.2031

Cooper Y (2021) Global Minima of Overparameterized Neural Networks. SIAM Journal on Mathematics of Data Science 3(2):676–691. 10.1137/19M1308943

Deaner RO, Isler K, Burkart J, et al (2007) Overall brain size, and not encephalization quotient, best predicts cognitive ability across non-human primates. Brain, Behavior and Evolution 70(2):115–124. 10.1159/000102973

Driscoll LN, Shenoy K, Sussillo D (2024) Flexible multitask computation in recurrent networks utilizes shared dynamical motifs. Nature Neuroscience 27:1349–1363. 10.1038/s41593-024-01668-6

Du SS, Zhai X, Póczos B, et al (2019) Gradient Descent Provably Optimizes Over-parameterized Neural Networks. In: International Conference on Learning Representations, URL https://openreview.net/forum?id=S1eK3i09YQ

Duncker L, Driscoll LN, Shenoy KV, et al (2020) Organizing recurrent network dynamics by task-computation to enable continual learning. In: Advances in Neural Information Processing Systems, vol 33. Curran Associates, Inc., pp 14387–14397

Durstewitz D, Vittoz NM, Floresco SB, et al (2010) Abrupt transitions between prefrontal neural ensemble states accompany behavioral transitions during rule learning. Neuron 66(3):438–448. 10.1016/j.neuron.2010.03.029

Gabi M, Neves K, Masseron C, et al (2016) No relative expansion of the number of prefrontal neurons in primate and human evolution. Proceedings of the National Academy of Sciences 113(34):9617–9622. 10.1073/pnas.1610178113

Glorot X, Bengio Y (2010) Understanding the difficulty of training deep feedforward neural networks. In: Proceedings of the Thirteenth International Conference on Artificial Intelligence and Statistics, Proceedings of Machine Learning Research, vol 9. PMLR, pp 249–256, URL https://proceedings.mlr.press/v9/glorot10a.html

Goudar V, Peysakhovich B, Freedman DJ, et al (2023) Schema formation in a neural population subspace underlies learning-to-learn in flexible sensorimotor problem-solving. Nature Neuroscience 26:879–890. 10.1038/s41593-023-01293-9

Grambsch PM (1994) Simple robust tests for scale differences in paired data. Biometrika 81(2):359–372. 10.1093/biomet/81.2.359

Handa T, Fukai T, Kurikawa T (2024) Single-trial representations of decision-related variables by decomposed frontal corticostriatal ensemble activity. eNeuro 11(8):ENEURO.0172-24.2024. 10.1523/ENEURO.0172-24.2024

Herculano-Houzel S, Collins CE, Wong P, et al (2007) Cellular scaling rules for primate brains. Proceedings of the National Academy of Sciences of the United States of America 104(9):3562–3567. 10.1073/pnas.0611396104

Huang A, Singh SH, Martinelli F, et al (2025) Measuring and Controlling Solution Degeneracy across Task-Trained Recurrent Neural Networks. In: Advances in Neural Information Processing Systems, 10.52202/085713-3517, URL https://papers.nips.cc/paper_files/paper/2025/hash/979d5a0ecc2cc3653928c5b793fc416b-Abstract-Conference.html

Izquierdo A, Brigman JL, Radke AK, et al (2017) The neural basis of reversal learning: An updated perspective. Neuroscience 345:12–26. 10.1016/j.neuroscience.2016.03.021

Kim CM, Chow CC, Averbeck BB (2025) Neural dynamics of reversal learning in the prefrontal cortex and recurrent neural networks. eLife 13:RP103660. 10.7554/eLife.103660

Kurikawa T, Haga T, Handa T, et al (2018) Neuronal stability in medial frontal cortex sets individual variability in decision-making. Nature Neuroscience 21(12):1764–1773. 10.1038/s41593-018-0263-5

MacLean EL, Hare B, Nunn CL, et al (2014) The evolution of self-control. Proceedings of the National Academy of Sciences 111(20):E2140–E2148. 10.1073/pnas.1323533111

Mante V, Sussillo D, Shenoy KV, et al (2013) Context-dependent computation by recurrent dynamics in prefrontal cortex. Nature 503(7474):78–84. 10.1038/nature12742

Marhounová L, Kotrschal A, Kverková K, et al (2019) Artificial selection on brain size leads to matching changes in overall number of neurons. Evolution 73(9):2003–2012. 10.1111/evo.13805

Miller EK, Cohen JD (2001) An integrative theory of prefrontal cortex function. Annual Review of Neuroscience 24:167–202. 10.1146/annurev.neuro.24.1.167

Miller JA, Constantinidis C (2024) Timescales of learning in prefrontal cortex. Nature Reviews Neuroscience 25:597–610. 10.1038/s41583-024-00836-8

Olkowicz S, Kocourek M, Lučan RK, et al (2016) Birds have primate-like numbers of neurons in the forebrain. Proceedings of the National Academy of Sciences 113(26):7255–7260. 10.1073/pnas.1517131113

Pagan M, Tang VD, Aoi MC, et al (2025) Individual variability of neural computations underlying flexible decisions. Nature 639:421–429. 10.1038/s41586-024-08433-6

Remington ED, Narain D, Hosseini EA, et al (2018) Flexible sensorimotor computations through rapid reconfiguration of cortical dynamics. Neuron 98(5):1005–1019.e5. 10.1016/j.neuron.2018.05.020

Stokes MG, Kusunoki M, Sigala N, et al (2013) Dynamic coding for cognitive control in prefrontal cortex. Neuron 78(2):364–375. 10.1016/j.neuron.2013.01.039

Sussillo D, Barak O (2013) Opening the black box: Low-dimensional dynamics in high-dimensional recurrent neural networks. Neural Computation 25(3):626–649. 10.1162/NECO_a_00409

Yang GR, Joglekar MR, Song HF, et al (2019) Task representations in neural networks trained to perform many cognitive tasks. Nature Neuroscience 22(2):297–306. 10.1038/s41593-018-0310-2

