## Supplemental Figures for "Network size regulates the balance between reuse and reconstruction of neural dynamics during reversal learning"

[*]Corresponding author: kurikawa@fun.ac.jp


### Supplementary Information

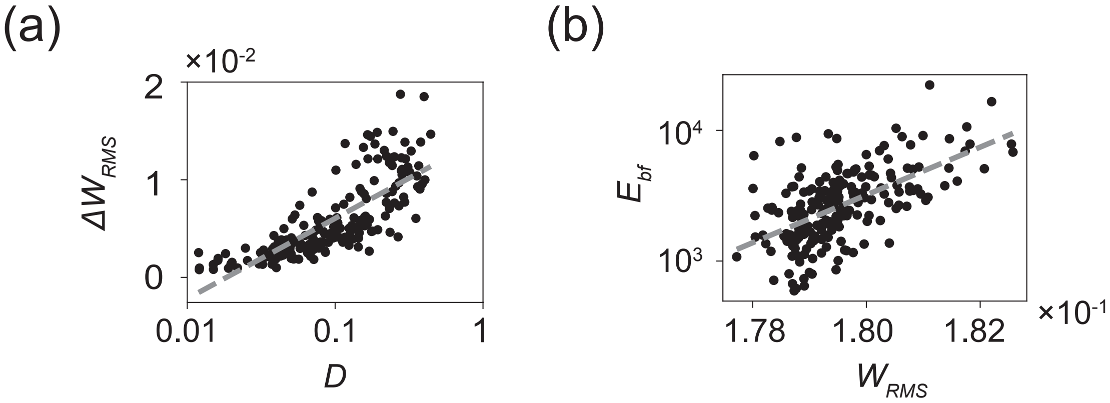


**Supplementary Fig. 1** Additional correlations between learning-related variables for networks with $N = 32$. (a) Scatter plot of $\Delta W_{\mathrm{RMS}}$ against $D$. The x-axis is shown on a logarithmic (base-10) scale. (b) Scatter plot of $E_{\mathrm{bf}}$ against $W_{\mathrm{RMS}}$. The y-axis is shown on a logarithmic (base-10) scale. Each point represents an independently initialized network (200 networks in total).
